# Proof-of-Concept of a Fluorescently Labelled TE1PA-Conjugated Murine Monoclonal Anti-D-Dimer Antibody for Fibrin-Targeted Imaging of Venous Thrombosis

**DOI:** 10.64898/2026.11.30.770395

**Authors:** Jamal Elhasnaoui, Philippe Robin, Simon Hennebicq, Virginie Gourdou-Latyszenok, Raphaël Tripier, Nathalie Le Bris, Maher Hojorat, Michel Chérel, Patricia Remaud-Le Saëc, Frédérique Blanc-Béguin, Romain Le Pennec, Cécile Tromeur, Pierre-Yves Le Roux, Francis Couturaud, Pierre-Yves Salaun, Catherine A. Lemarie

## Abstract

**Objective:** The diagnosis and characterization of venous thromboembolism (VTE) remain challenging. Conventional imaging, ultrasonography for deep vein thrombosis (DVT), computed tomography pulmonary angiography for pulmonary embolism (PE), and ventilation/perfusion (V/Q) scintigraphy in selected clinical settings-primarily, detects vascular obstruction, intravascular filling defects or V/Q mismatches, but provides limited information on thrombus composition, biological activity, or evolution. Molecular imaging offers an opportunity to directly targets molecular components of the clot. Targeted imaging probes recognizing D-dimer (D-D) interface on thrombus-associated crosslinked fibrin might represent a promising strategy for molecular imaging of thrombosis. We developed a fluorescently labeled anti-D-dimer antibody and validated its selective binding to the D-D interface of cross-linked fibrin using both human and mice clot models, establishing its potential as a molecular imaging probe for thrombosis.

**Approach and Results:** A murine monoclonal anti-human fibrin D-dimer antibody was produced, purified, and conjugated to the bifunctional chelator TE1PA (1-(2-pyridylmethyl)-1,4,8,11-tetraazacyclotetradecane-4-acetic acid), enabling subsequent radiolabelling with copper-64 (⁶⁴Cu) for future positron emission tomography (PET) imaging. For fluorescence-based investigations, the antibody was labelled with the fluorophore CF555. The resulting fluorescent conjugate (CF555-IgG-TE1PA) was evaluated in human and murine clot models under static and flow conditions. Probe binding was assessed using fluorescence microscopy, while specificity was verified using competitive binding assays. CF555-IgG-TE1PA selectively bound the D-D interface on cross-linked fibrin fibers in both in vitro and ex vivo clots, generating significantly stronger fluorescence than non-thrombotic substrates. Competitive binding assays with purified human D-D fragments demonstrated a marked decrease in signal after pre-incubation with excess unlabeled antibody, confirming specific recognition of the D-D epitope.

**Conclusion:** This study established the feasibility of using a fluorescent anti-D-D interface antibody to target thrombus-associated crosslinked fibrin. These findings provide a foundation for the development of D-D-targeted molecular imaging agents with the potential to improve the specificity and sensitivity of VTE diagnosis.

**What are the Clinical Implications?:** Accurate thrombus detection and assessment of thrombus activity remain as important unmet clinical needs in the diagnosis and management of venous thromboembolism. This study demonstrates the ability of a murine anti-D-dimer (anti-D-D) IgG antibody to recognize fibrin-associated D-dimer (D-D) epitopes in human and murine thrombi under both static and flow conditions, supporting its potential as a molecular imaging probe for venous thrombosis.

The antibody’s specificity for cross-linked fibrin D-D epitopes offers opportunities for targeted thrombus visualization, potentially improving the identification and localization of thrombotic events. Importantly, the preservation of its binding specificity following conjugation to the TE1PA chelator provides a foundation for future positron emission tomography (PET) imaging applications following radiolabelling with copper-64 (⁶⁴Cu).

Together, these findings support the development of an antibody-based molecular imaging platform that could ultimately contribute to more precise thrombus detection and characterization. Further preclinical investigations are required to establish its diagnostic performance, biodistribution, and suitability for clinical translation.

**Graphical abstract:** 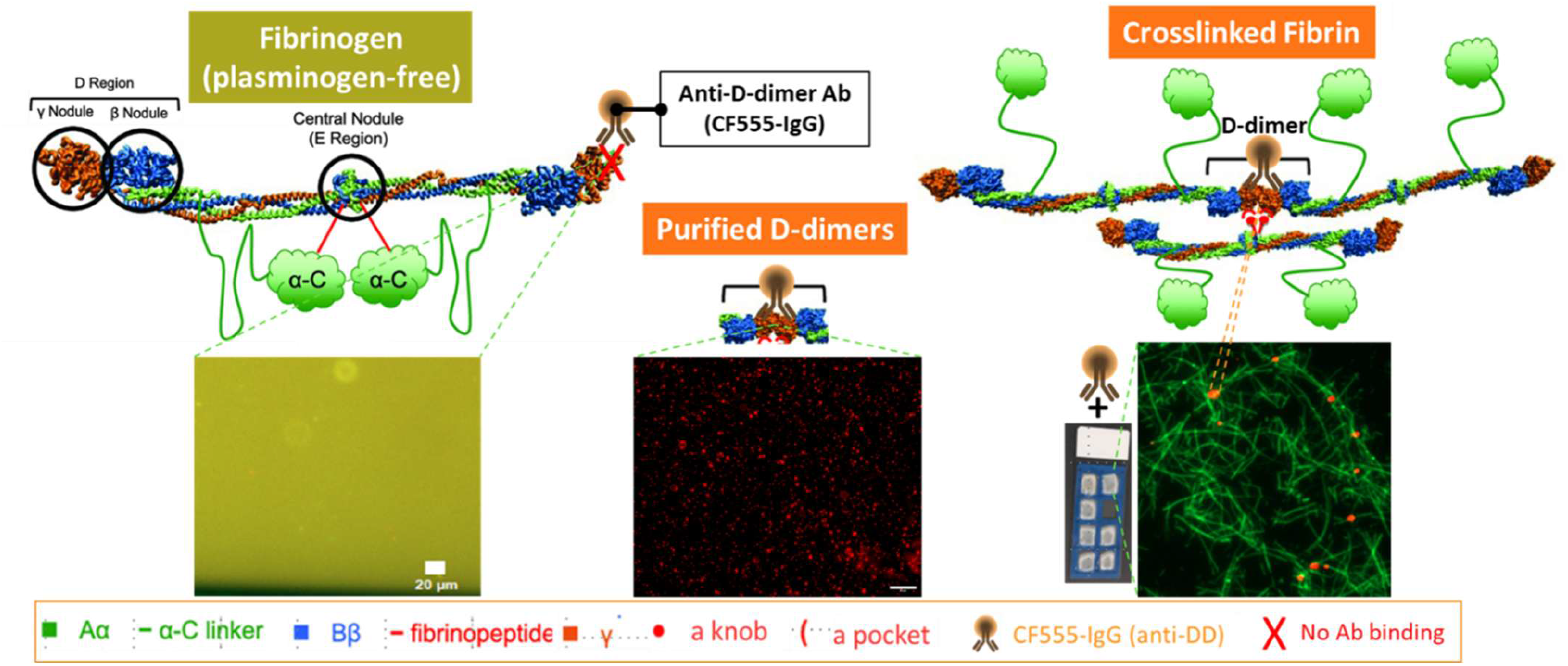

## Introduction

Venous thromboembolism (VTE), encompassing deep vein thrombosis (DVT) and pulmonary embolism (PE), is the third most common cardiovascular disease after myocardial infarction and stroke, with an annual incidence of approximately 1-2 cases per 1,000 adults^1^. Despite advances in anticoagulant therapy, VTE remains associated with substantial morbidity and mortality, including increasing recurrence rates of up to 35% at five years, as well as a three-month mortality of 10%^2^. Furthermore, long-term management of VTE continues to be challenging, particularly in cases of unprovoked and/or recurrent VTE, where decisions on extended anticoagulation should be taken^3,4^. Anticoagulation effectively reduces recurrent VTE and prevents long-term complications such as post-thrombotic syndrome and chronic thromboembolic pulmonary hypertension^5^. However, its initiation in absence of clot-specific molecular insights exposes 2/3 of patients to substantially high risk of bleeding^6^. Determining the optimal duration of therapy remains a major clinical challenge, particularly in patients with unprovoked or recurrent VTE, where the benefits of extended anticoagulation must be carefully balanced against the associated risk of bleeding^7^.

Current VTE diagnostic imaging relies primarily on identifying the anatomical or hemodynamic consequences of thrombosis rather than directly visualising thrombus composition or biological activity^8^. Compression ultrasonography (CUS), the first-line imaging modality for DVT, detects venous obstruction based on loss of vein compressibility but the prognostic impact of clot properties measured using US electrography remain uncertain ^9–11^. Computed tomography pulmonary angiography (CTPA), the clinical standard for PE, identifies intraluminal filling defects but provides little information on thrombus age, composition, stability, or ongoing fibrinolytic activity^12^. In patients with contraindications to iodinated contrast media, ventilation/perfusion (V/Q) scintigraphy remains an established alternative. Together, these techniques accurately detect the presence of thrombi but offer limited insight into their underlying molecular characteristics.

The dosage of circulating D-D fragments, generated during plasmin-mediated enzymatic degradation of cross-linked fibrin, the most abundant clot component, is recommended because of its high sensitivity to rule out VTE in patients with non-high pretest clinical probability^13^. However, elevated D-D levels are highly non-specific for VTE and occur in a wide range of conditions, including infection, malignancy, inflammation, pregnancy, and recent surgery^14,15^. Moreover, plasma D-D measurements provide no spatial information regarding thrombus location or burden and cannot distinguish acute thrombosis from residual or chronic thrombi. The disconnect between systemic biomarkers and anatomical imaging therefore represents a major unmet need in VTE diagnosis and management.

Molecular imaging offers a potential solution by directly targeting thrombus-specific biomarkers^16,17^. Among these, cross-linked fibrin is a particularly attractive molecular target because it is abundant within thrombi yet essentially absent from circulating blood. Unlike soluble D-D fragments measured in plasma, the D-D interface exposed within thrombus-associated cross-linked fibrin is confined to the thrombus itself and constitutes a unique epitope that persists throughout thrombus maturation, providing a highly specific molecular signature of thrombosis^18,19^. Molecular imaging probes targeting this epitope could therefore enable direct visualisation of thrombi while providing information beyond that available from conventional anatomical imaging.

Several molecular imaging strategies have been developed to target fibrin, including peptides, antibodies, and small-molecule probes labeled for magnetic resonance imaging, positron emission tomography (PET), and optical imaging^20^. These approaches have demonstrated the feasibility of fibrin-targeted imaging in experimental thrombosis models, supporting the concept that molecular characterisation of thrombi may complement conventional anatomical imaging^20^. Nevertheless, few probes have specifically targeted the D-D interface of cross-linked fibrin, and their potential for highly specific thrombus detection remains incompletely explored^19,21^.

In the present study, we developed a fluorescently labeled murine anti-D-dimer monoclonal antibody and evaluated its specificity for the D-D interface on cross-linked fibrin using human and murine *in vitro* clot models formed under static and flow conditions. Our findings provide a proof-of-concept for targeting D-D interface for the molecular imaging and specific detection of fibrin-rich thrombi.

## Materials and Methods

### Preparation of the fluorescent anti D-dimer epitope antibody (CF555-IgG-TE1PA) conjugate

#### Murine anti human D-dimer epitope antibody production

The probe used in this set of *in vitro* validation experiments is a murine monoclonal anti-D-dimer antibody that was produced according to the study by Rylatt DB, et *al.,*^22^. The production of IgG anti-D-dimer antibodies was contracted to RD-Biotech®, a company specialized in recombinant antibody engineering and manufacturing. Antibody sequences were derived from previously established hybridomas and used for recombinant antibody production. Expression was performed by transient transfection in a 30 mL cell culture system. Antibody expression was monitored by Western blot analysis throughout the culture period. Following purification, quality control was conducted using SDS-PAGE to assess purity and integrity and NanoDrop spectrophotometry to determine antibody concentration (Supplementary Figure 1). A certificate of analysis summarizing all production and quality control data was provided for each antibody batch. The anti D-dimer antibody used in this study is primarily supplied in its pre-conjugated form with TE1PA; 1-(2-pyridylmethyl)-1,4,8,11-tetraazacyclotetradecane-4-acetic acid; a bifunctional chelator suitable for radiolabelling with copper-64 (^64^Cu).

#### TE1PA conjugation of the murine anti human D-dimer epitope antibody

The anti-D-dimer IgG antibody was first conjugated to the bifunctional chelator p-SCN-Bn-TE1PA using a previously described procedure^23–25^, prior to subsequent fluorescent labelling with CF555. Briefly, p-SCN-Bn-TE1PA (0.179 mg, 216 nmol), dissolved in 0.1 M HCl, was added to the anti-D-dimer IgG antibody (RD-Biotech®; 1.62 mg, 10.8 nmol) in 0.3 M carbonate buffer (pH 8.6), corresponding to an initial chelator-to-antibody molar ratio of 20:1. The reaction mixture was stirred overnight at room temperature, and excess unreacted chelator was removed by NAP-5 gel filtration chromatography using 0.1 M sodium acetate buffer (pH 6.0). The purified TE1PA-conjugated antibody (IgG-TE1PA) was thus obtained in a buffer compatible with subsequent radiolabelling, avoiding the need for an additional buffer exchange. The immunoconjugate concentration was determined by UV-visible spectrophotometry using a NanoDrop spectrophotometer (Thermo Fisher Scientific). The average degree of conjugation, determined according to previously established procedures^23–25^, was approximately two TE1PA chelator per IgG molecule.

#### Anti-D-dimer labelling and (CF555-IgG-TE1PA) conjugate generation

For fluorescence-based assessment of antibody binding to D-D epitopes on cross-linked fibrin, the IgG-TE1PA conjugate was labelled with CF555 using the Mix-n-Stain CF555 antibody labelling kit (Biotium, #92254), according to the manufacturer’s protocol B. Briefly, the anti-D-dimer IgG-TE1PA conjugate (1 mg/mL) was mixed with 1X reaction buffer and transferred to the vial containing lyophilised CF555 dye. After vortexing, the mixture was incubated for at least 20 min at room temperature in the dark. Subsequently, 150 µL of storage buffer was added to obtain a final antibody concentration of 0.20 µg/µL. The resulting CF555-IgG-TE1PA conjugate was stored at 4°C and used for a maximum of two weeks after labelling.

### Blood sampling and plasma preparation protocol

#### Human blood collection and plasma preparation

Blood from healthy volunteers (CPP: 20-BRES-01) was collected into 2.7mL polypropylene tubes containing 2.3% tri-sodium citrate (1:10 v:v) and served for *in vitro* whole blood (WB) and plasma clotting assays. Platelets-rich (PRP) and platelets-poor plasma (PPP) samples are obtained according to Dhurat et *al.,*^26^. In brief, PRP samples were obtained after a first soft spin at 150g for 15 minutes at 4°C of citrated WB, while PPP samples were obtained after a second fast spin at 2000g for 15 minutes. The resulting plasma samples were immediately used for the *in vitro* testing of the antibody.

#### Mice blood collection and plasma preparation

Blood from C57BL/6J wild type male mice was collected into 1.5mL Eppendorf tubes containing 2.3% tri-sodium citrate (1:10 v:v). PRP samples were obtained after a first soft spin centrifugation at 1000g for 15 minutes at 4°C of citrated WB, while PPP samples were obtained after a second fast spin at 10,000g for 15 minutes at 4°C. The resulting plasma samples were immediately used for the *in vitro* testing of the antibody.

### Use of CF555-IgG-TE1PA anti-D-dimer antibody for D-dimer epitope binding on crosslinked fibrin from in vitro-generated clots

#### Under static conditions

The CF555-IgG-TE1PA anti-D-dimer antibody was used on human and murine *in vitro*-generated clots. WB and PRP/PPP clotting was performed using an eight chamber Nunc™ Lab-Tek™ II Chamber Slide™ System (Fisher scientific, #154534). Each chamber received 150µL of plasma or WB, 1.5µL of prelabelled fibrinogen (Alexa488-labelled human fibrinogen, f.c. 15µg/mL, Fisher Scientific, #F13191, or 2µL of FITC-labelled mouse purified fibrinogen, f.c. 15µg/mL, Innovative Research, #IMSFBGFITC1MG) to visualize neo-formed fibrin fibres, and 2µL of the CF555-IgG-TE1PA anti-D-dimer antibody (f.c. 0.0039µg/µL). Platelets were labelled shortly before induction of coagulation, with 0.5µL of a CF350(blue)-labelled Wheat Germ Agglutinin (CF350-WGA, f.c. 5µg/mL, Biotium, 29021-1). WGA is a carbohydrate-binding lectin that has high affinity for sialic acid and N-acetyl glucosamine moieties of glycoproteins on the cell membrane of platelets^27^.

The coagulation cascade of blood and plasma samples was activated by the sequential addition of 15µL of 0.2M CaCl_2_ (f.c. 30mM) (Sigma, #442909-1KG), and 7.5µL of a tissue factor (TF) mix (f.c. 1.375 pmol/L) (Dade Innovin, #B4212-40). This TF mix contained recombinant human TF, synthetic phospholipids (thromboplastin), calcium, heparin inhibitor, in addition to a buffer solution and BSA as a stabilizer. A HEPES solution (pH 7.4, HEPES 20 mM, 136 nM NaCl, and 2.7 nM KCl; Ampliqon, #AQ60060.0100), with 0.1% BSA, was used as a buffer solution for all the experiments at a volume ratio of (1:10 HEPES : Plasma/blood). Immediately upon calcium and TF addition, the resulting mix was gently mixed by pipetting up and down for a few times and distributed in the different chambers. The plate is then protected from light and coagulation is left to take place at 37 °C for 2h. Resulting clots are then washed 3x for 5 minutes with 1X PBS (Phosphate Buffered Saline) to remove salts and impurities, and fixed with 10% formalin overnight at 4°C. The fixed clots were again washed 3x for 5 minutes with 1X PBS, and left to dehydrate overnight at 4°C in a 30% (m:v) sucrose solution (Fisher bioreagents, BP220-1). The dehydrated clots were then embedded in OCT (cellpath, KMA-0100-00A) and frozen at -80°C until use (Figure 1a).

**Figure 1.**
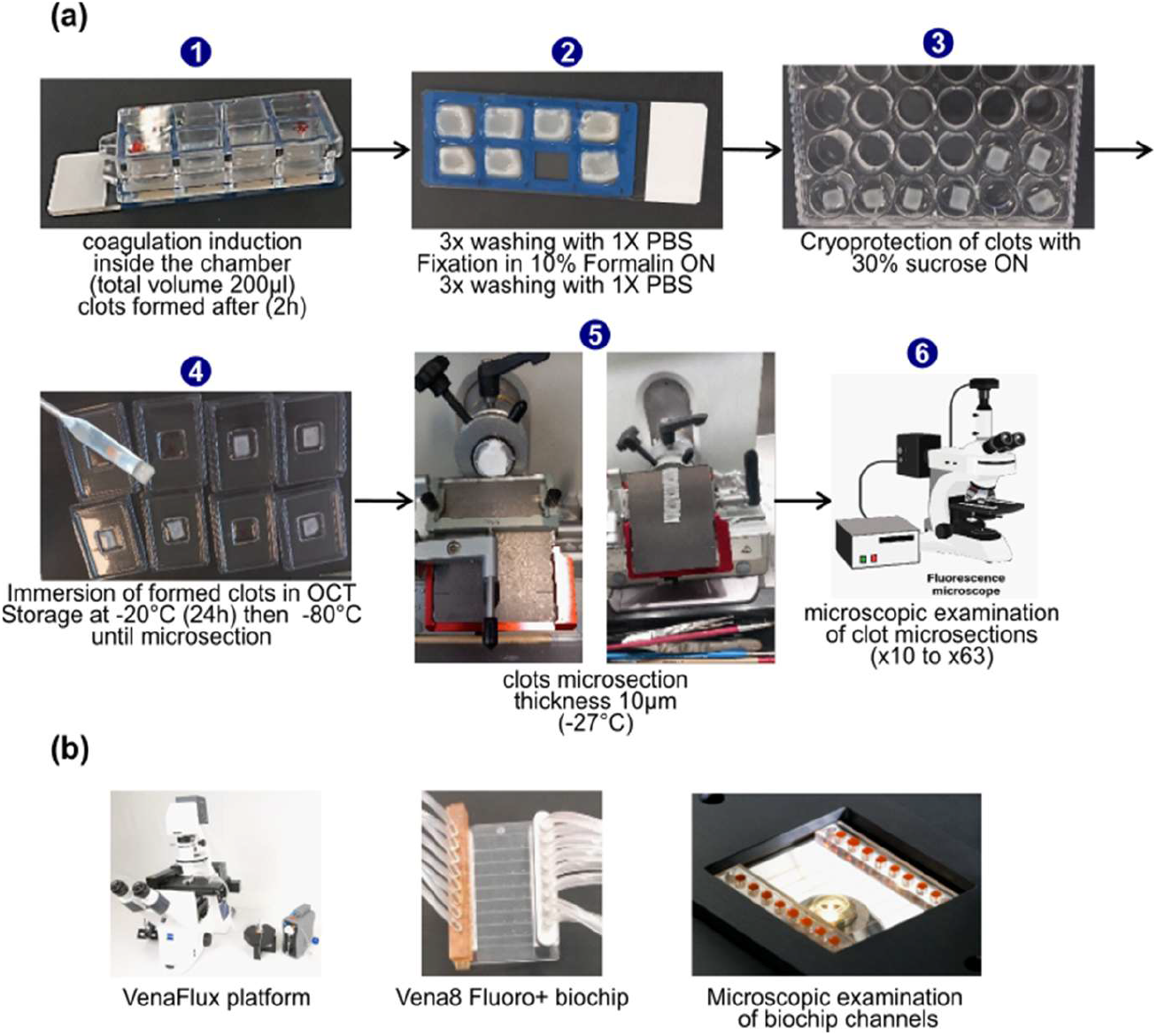
The main steps of in vitro clot generation assays. **(a)**, The steps from 1 to 6 resume the generation of static in vitro clots, induction of coagulation, fixation, washing, cryoprotection, embedding, and microsectionning. **(b)**, VenaFlux system used for in vitro clot formation under flow conditions. ON: Overnight; OCT: Optimal Cutting Temperature compound.

#### Under flow conditions

The CF555-IgG-TE1PA anti-D-dimer antibody was used on WB and plasma clots formed under flow conditions. To this end, human and murine clots were formed under flow conditions by application of a shear stress of 67 and 20 dyne/cm², respectively^28^. The microclots were formed inside Vena8 flow fluoro+ biochips from Cellix (Cellix, V8CF-400-100-02P10). The eight channel biochip (400µm(W) x 100µm(D) dimensions) (Figure 1b), was coated overnight at 4°C with either TF or rat tail type I collagen (Merck, C3867) to induce coagulation or with HEPES and BSA used as negative controls. Upon pre-coating, micro-channels were washed and blocked with 40µL of 0.1% BSA-containing HEPES solution for 2h at room temperature. Clots were formed under flow inside the biochip by transfusing the microchannel with re-calcified WB or plasma (60mM CaCl_2_ in HEPES, pH 7.4, at 1:10 HEPES:Plasma ratio). The transfusion was achieved using a Cellix microfluidic Mirus Evo pump in aspiration mode. The ability of CF555-IgG-TE1PA anti-D-dimer antibody to label D-D epitope on preformed clots was tested by transfusing the antibody solution using a shear rate of 3 dyne/cm².

#### D-dimer-binding competition assay

The CF555-IgG-TE1PA anti-D-dimer antibody was incubated with human purified D-D fragments (crosslinked fibrin degradation byproducts). Two different D-D concentrations were used at 0.0003 µg/µL and 0.00003 µg/µL to test whether CF555-IgG-TE1PA anti-D-dimer antibody signal is proportional to D-D concentration. Furthermore, the probe was challenged to bind D-D fragments by its incubation with an excess (20-fold excess) of the unlabelled anti D-dimer antibody (IgG-TE1PA).

### Microscopic imaging of native and in *vitro*-generated clots

#### Epifluorescence microscopy

Antibody binding efficacy to fibrin D-dimer epitopes was tested by adding the probe before and after coagulation induction. The CF555-IgG-TE1PA anti-D-dimer antibody is incubated with WB and PPP/PRP samples before inducing coagulation. In this case, after clot fixation and washing, 10 µm thick microsections of the resulting pre-labelled clots were mounted between slides and coverslips and directly observed under an epifluorescence microscope objective with a numerical aperture of 0.65-0.95. On the other hand, 10 µm thick unlabelled clot microsections were also subjected to immunostaining. Briefly, slides with unlabelled clot microsections were taken from -80°C freezer and left at room temperature for 10 minutes. Slides were rehydrated by incubation in 200µL 1X PBS for 10 minutes at room temperature, permeabilized with a 0.5% Triton-containing 1X PBS for 10 minutes at room temperature. After a gentle washing with 1X PBS for 10 minutes, slides were incubated with a 10% BSA solution for 30 minutes at room temperature to block antibody nonspecific binding. The slides were then incubated overnight at 4°C with a CF488 (Biotium, 92253) labelled polyclonal rabbit anti-fibrin(ogen) antibody (ab34269, dilution 1:500), alone or together with the CF555-IgG-TE1PA anti-D-dimer antibody at a dilution of 1:100 (f.c. 0.0039µg/µL, same concentration used for labelling before coagulation). Shortly before mounting, slides were incubated with WGA-CF350 for 10 minutes to label platelets. Slides are then washed 3x for 5 minutes with 1X PBS, mounted, protected from light, sealed, and observed using a Zeiss microscope within the next 24 hours.

#### Electron microscopy

To analyze species-related clot ultrastructure differences, human and murine *ex vivo*-generated clots and native thrombi were compared using scanning electron microscopic (SEM) imaging. Murine venous thrombi were obtained from 8 weeks-old male C57BL/6 mice from Charles River using the stasis-induced deep vein thrombosis model involving complete ligation of the inferior vena cava (IVC), as previously described^29^. Only animals with a thrombi were included. Of the two surgery performed, two animals were included in the study. The unlabelled *ex vivo* clots from both species were prepared for SEM imaging according to the ISTH standardization guidelines described in^30^. Briefly, clots were fixed overnight with 10% formalin at 4°C, washed 3x for 5 minutes with 1X PBS, and dehydrated for 15 minutes at ethanol:water baths of increasing ethanol concentrations, 50% (2x 10 minutes), 70% (2x 10 minutes), 90% (2x 10 minutes), and 3x 10 minutes at pure ethanol. Next, clots were chemically dried for 15 minutes at different HexaMethylDiSilazane (HDMS):ethanol baths of increasing HMDS concentrations (1:3, 1:1, 3:1) and twice at pure HMDS for 15 minutes. The resulting clots were left to dry further at room temperature under a vacuum hood for additional 4 hours. Dry clots were ready for metallisation and for SEM imaging. The resulting human and murine SEM micrographs were visually compared to inspect eventual differences in the thickness, and heterogeneity of fibrin fibres. The Ethics Committee of Brest University Hospital approved the study protocol (CCP [Comité de Protection des Personnes]-Ouest 6–390).

## Results

### The CF555-IgG-TE1PA anti-D-dimer antibody recognises the D-D region of polymerized fibrin in different blood matrices

#### Under static conditions

The CF555-IgG-TE1PA anti-D-dimer antibody targets a conformational epitope within the D-D interface formed by longitudinal crosslinking of adjacent D domains in polymerized fibrin (Graphical Abstract). The CF555-IgG-TE1PA anti-D-dimer antibody specific staining was detected in clots formed from platelet-poor plasma (PPP), platelet-rich plasma (PRP), and whole blood (WB), demonstrating recognition of cross-linked fibrin across increasingly complex biological matrices, including in the presence of circulating blood cells (Figure 2a).

**Figure 2.**
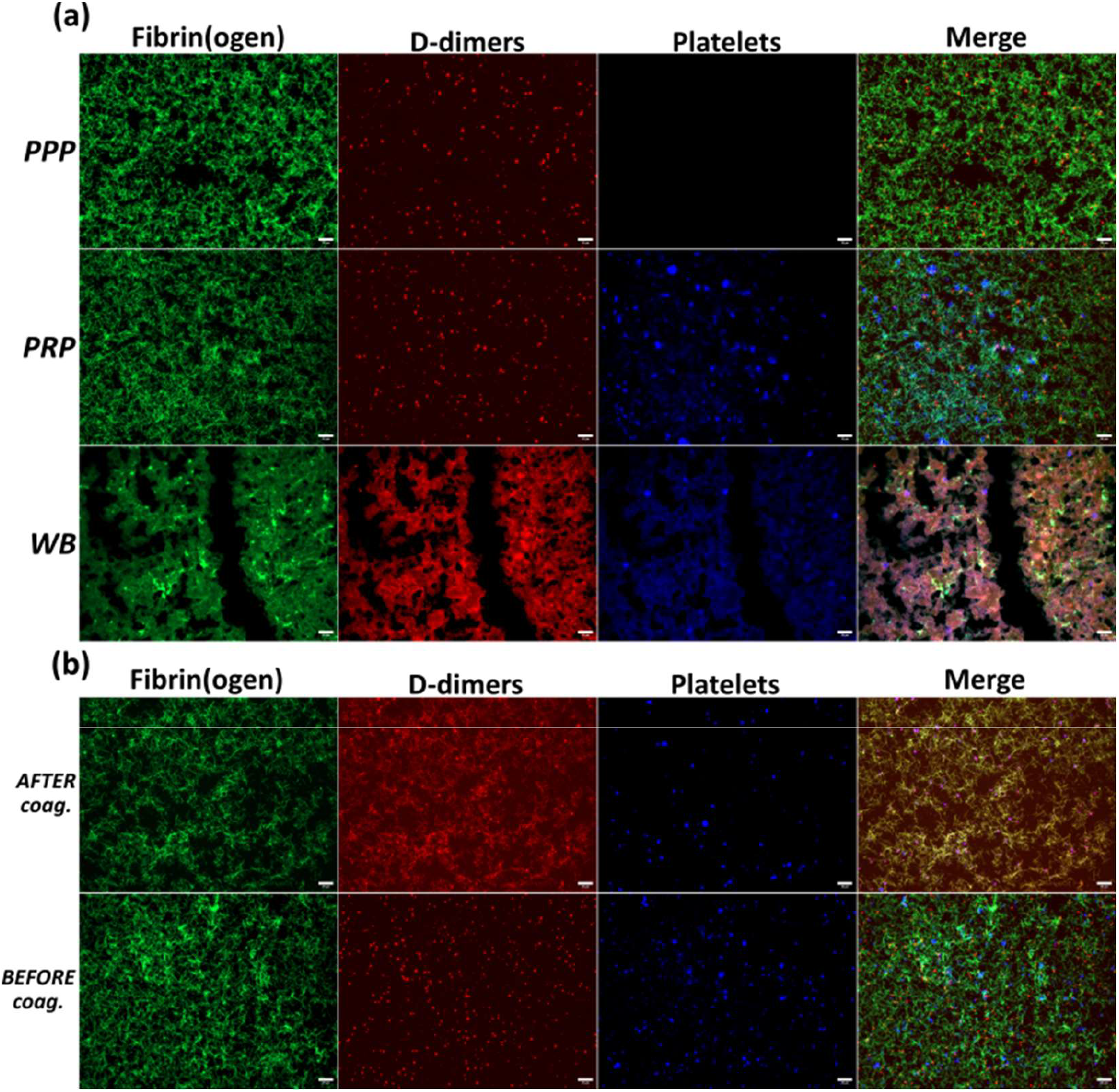
Immunofluorescence micrographs of in vitro clots from human PPP, PRP or WB samples. (a) CF555-IgG-TE1PA anti-D-dimer antibody (red) specifically stained the D-D interface on crosslinked fibrin when incubated with clots, alexa488-prelabelled fibrinogen (green), and WGA-CF350 (bleue) for platelets staining. Alexa488-prelabelled fibrinogen was spike in prior to coagulation induction into each preparation at a final concentration of 15µg/mL to allow visualization of neo-formed fibrin fibres. Platelets were stained with CF350-labelled (blue) Wheat Germ Agglutinin conjugate (final concentration 5µg/mL). (b) CF555-IgG-TE1PA anti-D-dimer antibody (red) also specifically stained the D-D interface on crosslinked fibrin when incubated after clot formation. Several independent experiments have been performed; PPP (n=8), PRP (n=3), WB (n=3). Scale bars, 20µm.

CF555-IgG-TE1PA anti-D-dimer antibody binding was also observed both when the antibody was present during clot formation and when applied to preformed clot sections. In both conditions, a clear punctate signal was detected along fibrin structures (Figure 2b), supporting the ability of CF555-IgG-TE1PA anti-D-dimer antibody to recognize its target within both forming and established fibrin clots.

#### Binding to purified D-dimers confirms recognition of the D-D epitope

To further establish the specificity of CF555-IgG-TE1PA anti-D-dimer antibody for the D-D region, its binding to purified human D-D fragments (Merck, #9321-100µg) was assessed (Figure 3a). The CF555-IgG-TE1PA anti-D-dimer antibody produced a clear punctate fluorescence signal on D-D fragments, consistent with the staining pattern observed on fibrin clots (Figure 3b). The fluorescence signal decreased at lower D-D concentrations and was markedly reduced in the presence of competing unlabeled antibody (e.g. IgG-TE1PA). Together, these findings support a concentration-dependent and specific recognition of the D-D region by the CF555-IgG-TE1PA anti-D-dimer antibody and are consistent with competition for the same target epitope.

**Figure 3.**
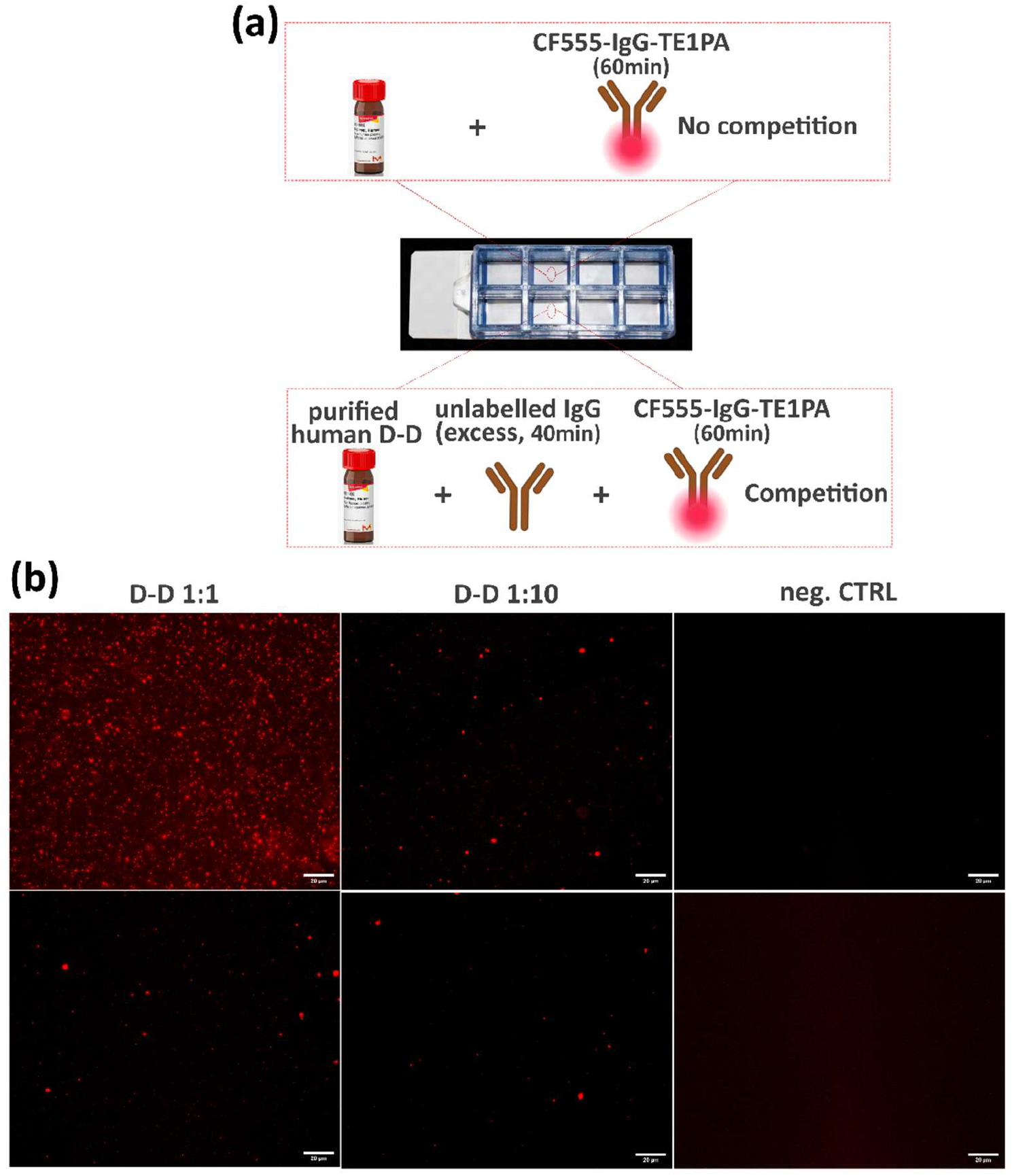
The CF555-IgG-TE1PA anti-D-dimer antibody binding competition assay results. (a), Schematic representation of the competition assay protocol. Eight-chamber microscopic slides with amovaibale wells are coated with varying concentration of human purified D-D fragments over night at +4°C, then washed with HEPES, pre-incubated either with unlabelled antibody follwoed by incubation with the fluorecently labelled antibody or directly with this latter. (b) Antibody stainning of human D-D fragments under non-competitive (first row) and competitive (second row) conditions (n=1). Negative control conditions correspond to coating the slide with HEPES. Scale bars, 20µm.

#### The antibody recognises D-D interface on clots formed under flow conditions

The ability of the CF555-IgG-TE1PA anti-D-dimer antibody to recognize the D-D epitope within cross-linked fibrin preformed under flow conditions was next evaluated. Consistent with the results obtained under static conditions, the CF555-IgG-TE1PA anti-D-dimer antibody labelled fibrin clots generated under flow from PPP, PRP, and WB matrices (Figure 4). Specific labelling was observed when the antibody was present during thrombus formation and when applied to preformed thrombi, demonstrating accessibility of the D-D epitope after clot formation. Binding was maintained whether coagulation was initiated on collagen- or tissue factor (TF)-coated surfaces (Figure 4).

**Figure 4.**
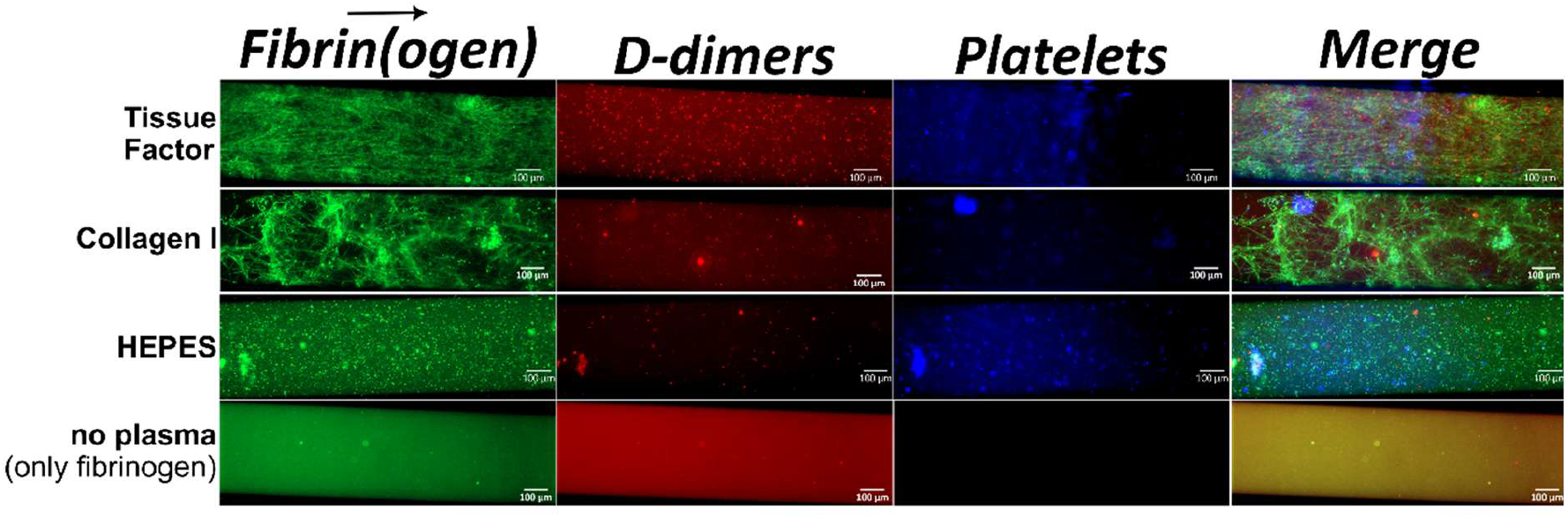
The CF555-IgG-TE1PA anti-D-dimer antibody binds to D-D interface on crosslinked fibrin fibers formed from PRP under flow conditions. Alexa488-fibrinogen was added to follow clot formation under flow conditions. Platelets were labelled with CF350-WGA briefly before flow application (final concentration 5µg/mL). Human PRP clots were formed using Vena Flow Cellix system by application of 20 dyne/cm² share stress for a total duration of 5 minutes. Anti D-D antibody was used at 0.003 µg/µL and Alexa488-fibrinogen at 15 µg/mL. The arrow indicates flow direction. Representative images of experiment in triplicates (n=3). Scale bars, 100 µm.

Specificity was further supported by negative-control conditions. No detectable CF555-IgG-TE1PA anti-D-dimer antibody signal was observed with purified fibrinogen in the absence of coagulation, indicating that non-cross-linked fibrinogen does not constitute a binding substrate for the antibody. Similarly, HEPES-coated microchannels, which did not support efficient thrombus formation, showed no specific labelling. Occasional weak fluorescence observed following recalcification in the absence of TF was consistent with limited spontaneous coagulation. Together, these findings demonstrate that the CF555-IgG-TE1PA anti-D-dimer antibody recognizes D-D–containing structures generated upon fibrin formation and cross-linking under flow conditions, while showing no detectable binding to fibrinogen alone. Complementary fluorescence microscopy experiments performed in PPP and WB further demonstrated CF555-IgG-TE1PA anti-D-dimer labelling within the fibrin network under flow conditions (Supplementary Figure 2).

#### The CF555-IgG-TE1PA anti-D-dimer antibody conjugate recognises murine crosslinked fibrin under static and flow conditions

Following characterization of the CF555-IgG-TE1PA anti-D-dimer antibody binding to human D-D and cross-linked fibrin, we next evaluated its cross-reactivity with murine fibrin to establish its suitability for preclinical studies. Murine models are widely used to investigate thrombus formation, propagation, and resolution, as well as to evaluate novel molecular imaging agents using intravital and high-resolution fluorescence microscopy ^31,32^.

The CF555-IgG-TE1PA anti-D-dimer antibody produced robust labelling of *ex vivo* PRP murine clots, whereas no specific fluorescence was detected in the corresponding negative controls (Figure 5). Specific labelling was maintained under static conditions, demonstrating that the antibody recognizes D-D-containing structures within murine cross-linked fibrin and supporting its suitable use in experimental mouse models of thrombosis.

**Figure 5.**
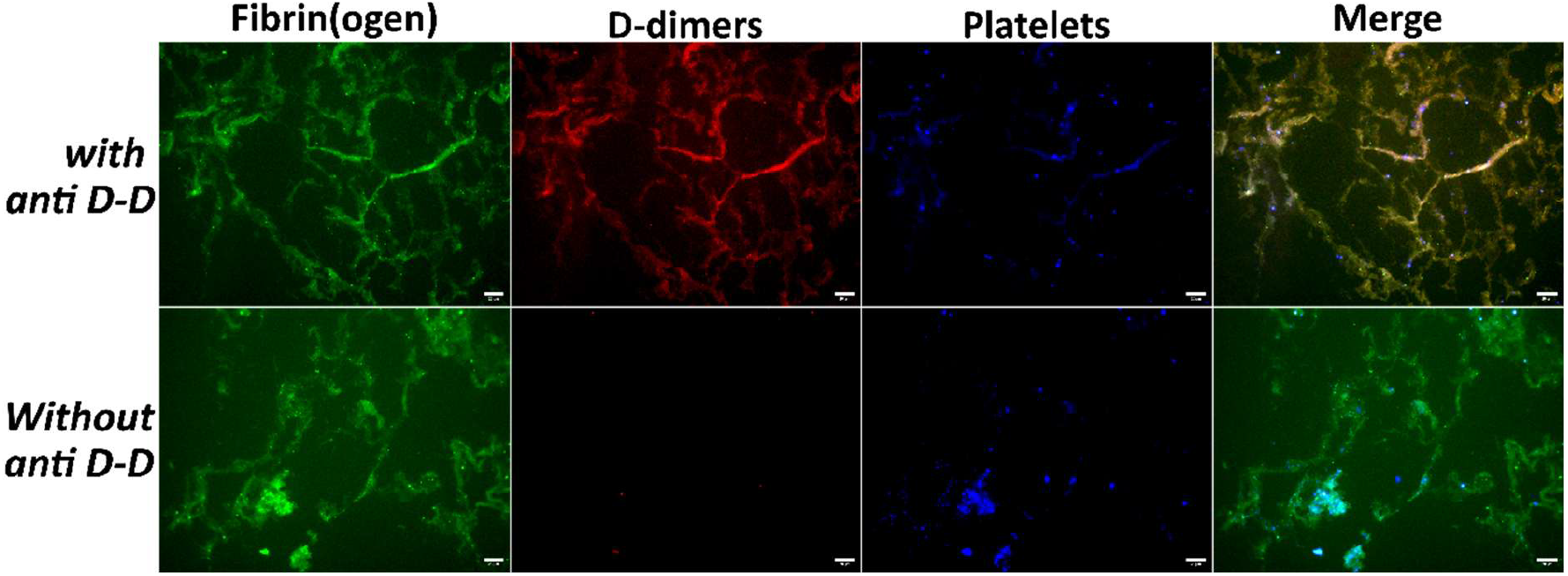
The CF555-IgG-TE1PA anti-D-dimer antibody binds to D-D interface on crosslinked fibrin from PRP of murine clots (first row) as compared to control condition (second row). Mouse FITC-fibrinogen was added to murine citrated plasma at a final concentration of 15µg/mL, the CF555-IgG-TE1PA anti-D-dimer antibody concentration was 0.003µg/µL. CF350-WGA labelled platelelts in blue (final concentration 5µg/mL). Representative images of experiment in triplicates (n=3). Scale bars, 20µm.

The distribution of the CF555-IgG-TE1PA anti-D-dimer antibody fluorescence differed between murine and human clots. Under comparable imaging conditions, fluorescence extended throughout the murine clot, whereas labelling of human clots appeared more spatially restricted (Figures 2 and 5). This distinct staining pattern suggests differences in the distribution or accessibility of the antibody target within murine and human fibrin networks and possibly reflects differences in the composition and structural organization of human and murine thrombi.

To further examine this species-dependent staining pattern at the microscale, small-volume plasma clots were generated directly on microscope slides in the presence of the CF555-IgG-TE1PA anti-D-dimer antibody. Fluorescence microscopy confirmed antibody-labelled fibrin structures in both human and murine plasma microclots, while revealing distinct patterns of fibrin organization and the CF555-IgG-TE1PA anti-D-dimer antibody signal distribution between the two species (Figure 6). These observations suggested that differences in fibrin organization and/or target accessibility could contribute to the species-dependent staining profiles and prompted further investigation of clot ultrastructure.

**Figure 6.**
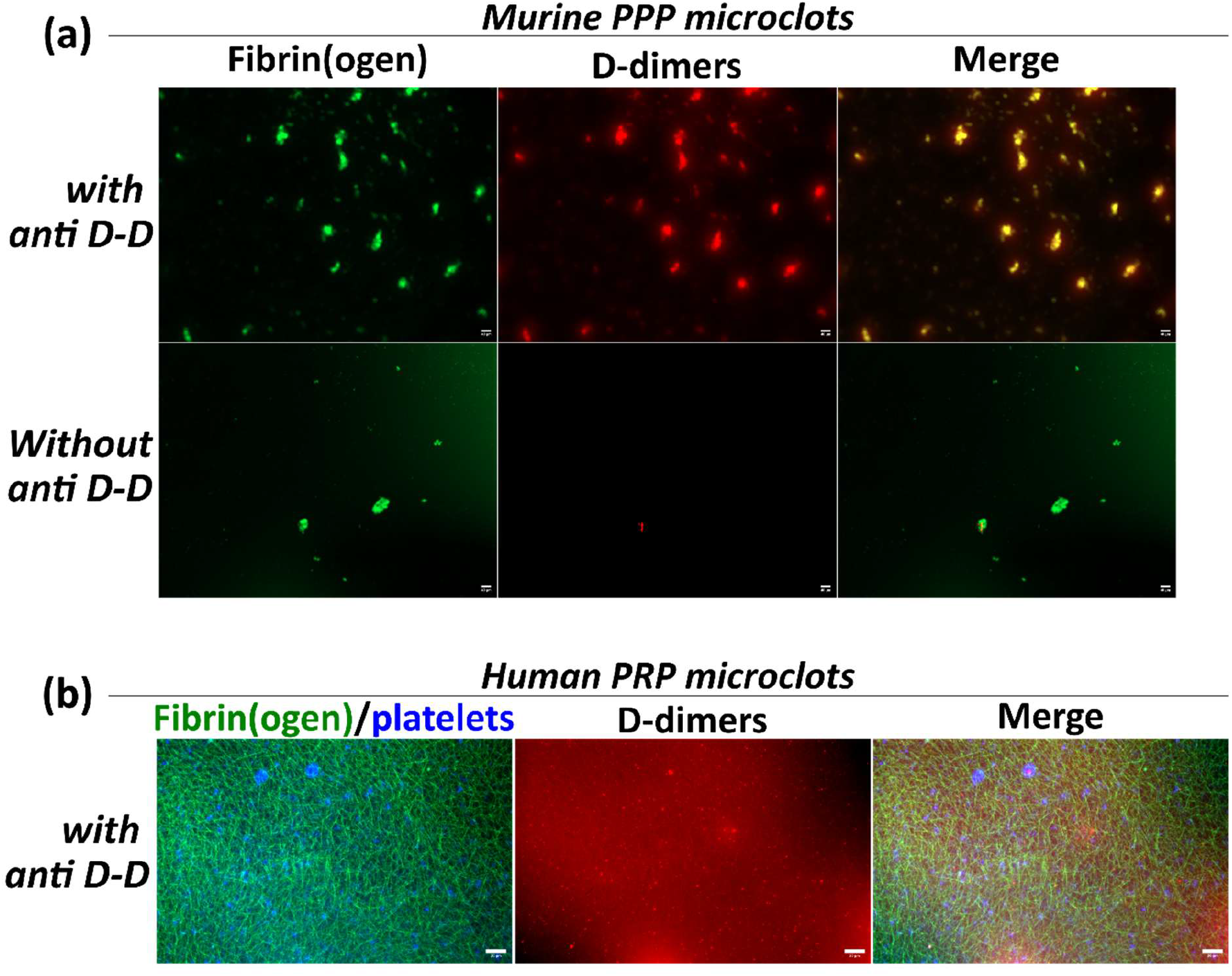
The CF555-IgG-TE1PA anti-D-dimer antibody labelling of fibrin structures in murine and human plasma microclots. Representative fluorescence microscopy images of small-volume plasma clots generated on microscope slides. Upper and lower panels show (a) murine and (b) human plasma microclots, respectively. Fibrin(ogen) staining (green), CF555-IgG-TE1PA anti-D-dimer antibody labelling (red), platelets (blue), and the corresponding merged image. Representative images of experiment in triplicates (n=3). Scale bars, 40 µm.

To investigate whether the distinct CF555-IgG-TE1PA anti-D-dimer antibody staining patterns observed between human and murine clots were associated with differences in thrombus architecture, the ultrastructure of native and *ex vivo* clots from both species was examined by scanning electron microscopy (SEM). Marked species-dependent differences were observed (Figure 7). Native human thrombi displayed a highly heterogeneous architecture, with abundant fibrillar material interspersed with larger cellular and particulate structures. In contrast, the surface of native murine thrombi appeared more compact and homogeneous, with individual fibrin fibres less readily distinguishable at the same scale. Differences were also evident in *in vitro* plasma clots, although both species formed clearly identifiable fibrillar networks. Human PPP clots exhibited a heterogeneous and highly interconnected network with fibres of variable apparent calibre, whereas murine PRP clots showed a comparatively more uniform fibrillar organization. Together, these observations reveal distinct fibrin and thrombus ultrastructural organization between the two species, which may contribute to differences in the distribution and accessibility of the CF555-IgG-TE1PA anti-D-dimer antibody binding sites observed by fluorescence imaging.

**Figure 7.**
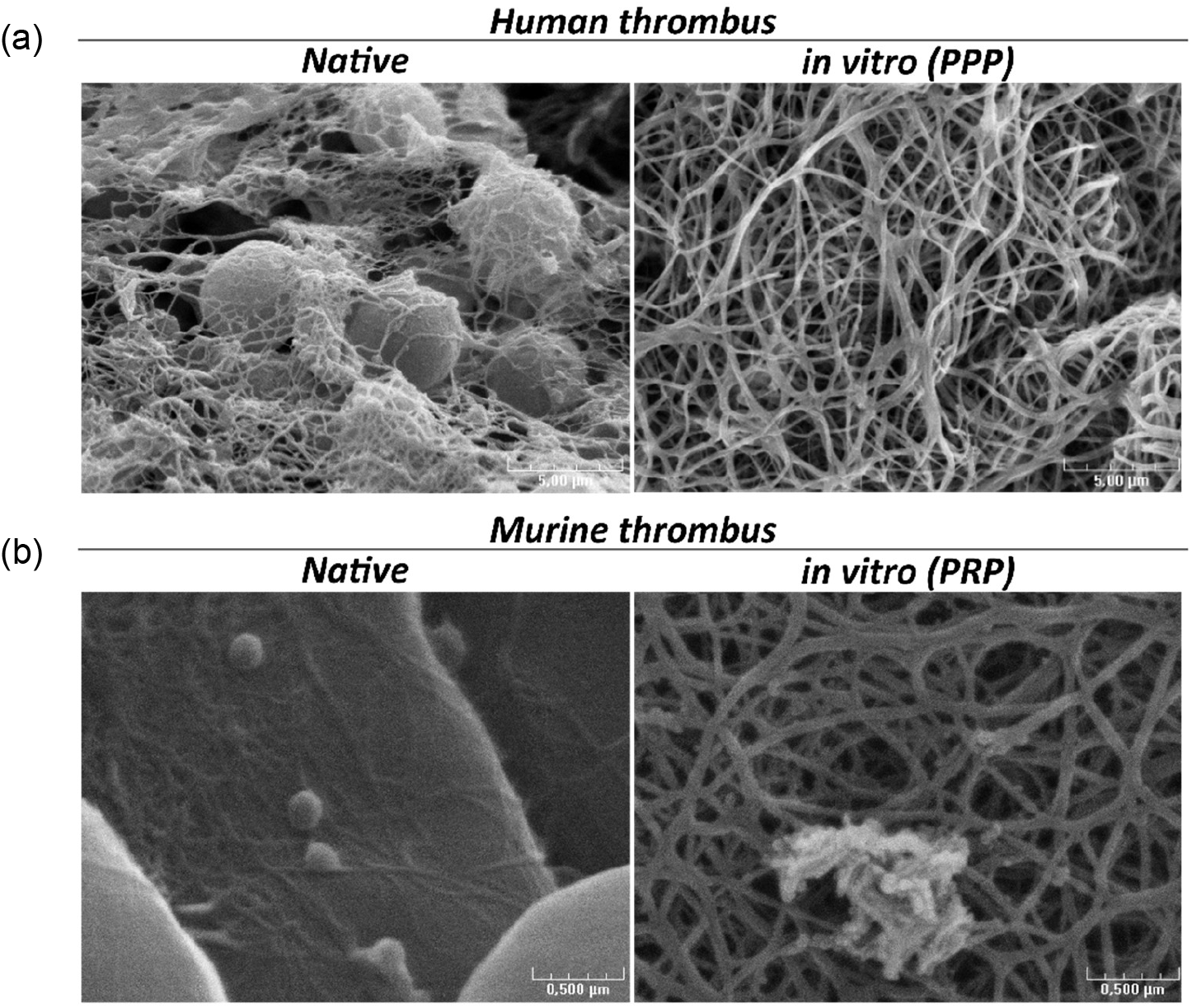
Scanning electron microscopy (SEM) micrographs of native and in vitro-generated human and murine thrombi/clots. (a) Native human thrombi exhibit a heterogeneous, compact architecture with entrapped cellular elements and fibrin fibers, whereas in vitro human PPP clots display a dense, interconnected fibrin network. (b) Native murine thrombi show a relatively smooth, compact surface with limited visible fibrin fibers, while in vitro murine PRP clots exhibit a more open fibrillar network with platelet aggregates. Scale bars, (a) 5 µm and (b) 0.5 µm. Representative images of in vitro experiment in triplicates (n=3) and native thrombi in duplicates (n=2).

## Discussion

Our present study provides a proof-of-concept that a fluorescently labelled anti-D-D antibody can be used as a molecular probe to detect human and murine thrombus-associated cross-linked fibrin. The CF555-IgG-TE1PA anti-D-dimer antibody recognized fibrin structures in human *ex vivo* clots under both static and flow conditions. Binding to purified D-D fragments, together with the reduction in fluorescence observed in competition experiments with the unlabelled antibody, further supported the specificity of our conjugate for its target. Importantly, recognition was preserved in increasingly complex biological environments, from platelet-poor plasma to platelet-rich plasma and whole blood. Collectively, these findings support the D-D interface associated with cross-linked fibrin as an accessible molecular target for thrombus imaging.

This targeting strategy differs conceptually from the measurement of soluble circulating D-dimer. The dosage of plasma D-dimers is widely incorporated into diagnostic algorithms because of its high sensitivity for ruling out VTE, but elevated concentrations are not specific to thrombosis and provide no information on thrombus location^14,15^. By contrast, molecular targeting of D-D epitopes retained within the thrombus-associated fibrin could provide spatial information directly associated with thrombotic material. Consistent with this concept, the CF555-IgG-TE1PA anti-D-dimer antibody showed no detectable binding to purified fibrinogen in the absence of coagulation and crosslinking, supporting preferential recognition of structures generated during fibrin formation and cross-linking rather than of the soluble fibrinogen precursor. Such discrimination is particularly relevant for molecular imaging, as the high concentration of circulating fibrinogen may contribute to nonspecific background signal when imaging probes lack sufficient selectivity for thrombus-associated fibrin^20^.

The preservation of the CF555-IgG-TE1PA anti-D-dimer antibody binding under flow further supports the accessibility of its target within a dynamic thrombotic environment. Recognition was maintained across different blood matrices and coagulation triggers and, importantly, the CF555-IgG-TE1PA anti-D-dimer antibody labelled preformed thrombi when administered after clot formation. This observation is particularly relevant to the intended imaging application, in which a molecular probe would be administered after a thrombus has already developed. Nevertheless, these *in vitro* flow models reproduce only selected aspects of the haemodynamic and biological complexity encountered *in vivo*, and the accessibility of the target after systemic administration remains to be established.

An important finding for subsequent preclinical development was the cross-reactivity of the CF555-IgG-TE1PA anti-D-dimer antibody with murine thrombi. Specific fluorescence was observed in murine cross-linked fibrin under static conditions, supporting the use of mouse models of venous thrombosis for further probe evaluation. This finding is particularly relevant given the molecular differences between human and mice fibrinogen, whose peptide chains share approximately 70-90% amino acid sequence identity^33^. Moreover, species-dependent recognition of crosslinked-fibrin(ogen) by anti-D-dimer antibodies has been reported, with one antibody recognising human but not murine fibrin(ogen)^34^. Thus, the ability of CF555-IgG-TE1PA to recognize thrombi from both species is encouraging for its preclinical development, although further studies are required to establish whether the same molecular epitope is recognized.

Despite this cross-species reactivity, fluorescence distribution differed markedly, with murine clots exhibiting more extensive staining than human clots under comparable imaging conditions. Scanning electron microscopic examination revealed distinct fibrin-network architectures, with native human thrombi displaying heterogeneous fibrillar and cellular structures, whereas native murine thrombi appeared more compact and homogeneous. Differences were also evident in *in vitro* fibrin networks, consistent with previous reports of species-dependent variations in fibrin ultrastructure^35,36^. These structural differences, potentially combined with variations in fibrinogen sequence and epitope accessibility, may contribute to the distinct antibody staining patterns.

Nevertheless, the observed cross-species reactivity is important for translation of this proof-of-concept toward *in vivo* imaging of venous thromboembolism. Murine models of venous thrombosis provide the opportunity to assess whether the molecular recognition demonstrated here is retained within an intact vascular and physiological environment and to investigate probe accumulation during thrombus formation, organization, and resolution. At the same time, the structural differences identified between human and murine thrombi emphasize that imaging characteristics obtained in mouse models may not translate quantitatively to human thrombosis. Future studies should therefore consider species-dependent differences in fibrin organization when interpreting target accessibility and imaging signal.

Beyond intrinsic differences in fibrin structure, the use of human tissue factor (TF) to initiate coagulation in both species, due to the nonavailability of validated commercial murine-specific tissue factor reagents, may have contributed to the observed variations in fibrin architecture and antibody staining. Although murine FVIIa binds both human and murine TF with high affinity, species-dependent differences in TF-FVIIa interactions and plasma sensitivity to human TF have been reported^37,38^. In particular, murine FVIIa binds both human and murine TF with high affinity, supporting the use of human TF to initiate murine coagulation^37^. In contrast, murine and human plasma differ in their sensitivity to human TF, resulting in differences in thrombin-generation and clotting kinetics and subsequent fibrin polymerisation^39^. Together, these differences may potentially influence fibrin network organisation and the accessibility of D-dimer epitopes for the CF555-IgG-TE1PA anti-D-dimer antibody in a species-dependent manner. Therefore, the distinct staining patterns observed between human and murine clots cannot be attributed exclusively to intrinsic species-specific fibrin properties. Nevertheless, the reproducible formation of antibody-positive murine clots supports the suitability of the human TF-based coagulation protocol for evaluating cross-species antibody recognition. Future studies using species-matched coagulation triggers could help distinguish intrinsic fibrin differences from those associated with coagulation initiation. Beyond fluorescence imaging, the IgG anti-D-dimer antibody was conceived for development toward nuclear molecular imaging and is already conjugated to the TE1PA chelator and is subject for subsequent radiolabelling with ^64^Cu and PET evaluation in future works. Such an approach could combine the molecular targeting demonstrated here with the depth-independent, whole-body detection capabilities of PET, potentially allowing non-invasive localization of thrombus-associated cross-linked fibrin. The present CF555-IgG-TE1PA anti-D-dimer antibody-based experiments should therefore be considered as a biological validation of antibody-target recognition rather than evidence of PET imaging performance itself. Subsequent studies with ^64^Cu-TE1PA-anti-D-D will need to establish radiochemical stability, pharmacokinetics, biodistribution, thrombus uptake, blood-pool clearance, thrombus-to-background ratios, and the ability to detect experimentally induced venous thrombosis in experimental models.

Several additional questions remain before the diagnostic potential of this strategy can be established. In particular, the present study does not determine how target accessibility changes with thrombus age, organization, fibrinolysis, or resolution. This question is especially relevant because one potential advantage of molecular imaging over conventional anatomical approaches would be to provide information related to the biological state of the thrombus. Longitudinal studies examining probe accumulation at defined stages of thrombus evolution will therefore be important. In addition, *in vivo* specificity will need to be evaluated in conditions associated with elevated circulating D-dimer and systemic fibrin turnover. Finally, the translational potential of our anti-D-dimer antibody toward clinical application for VTE diagnostic imaging would require consideration of several other aspects including immunogenicity, dosimetry, and optimization of pharmacokinetics.

In conclusion, this study establishes the feasibility of targeting D-D-containing structures within cross-linked fibrin using a fluorescent anti-D-dimer antibody and demonstrates recognition of human and murine thrombi under static and flow conditions. Binding to preformed thrombi and the absence of detectable recognition of fibrinogen support the potential of this strategy for molecular detection of established thrombotic material. Cross-reactivity with murine fibrin provides a basis for subsequent *in vivo* validation, while the observed interspecies differences in thrombus ultrastructure highlight important considerations for translation. Together, these findings provide the biological foundation for further development of the antibody platform, including evaluation of ^64^Cu-TE1PA derivatives for PET-based molecular imaging of VTE.

## Acknowledgements

This work has been supported by a grant from the French National Agency for Research called “ThromPET” (ANR-21-CE19-0021) and “Investir l’Avenir” Labex IRON (ANR-11-LABX-0018-01). This work was also supported by a grant from the French National Research Agency (ANR) under the program ’Investissements d’Avenir’ (France Life Imaging, ANR-11-INBS-0006) as well as a grant from INNOVEO (Brest University Hospital Endowment Fund).

The authors would like to thank l’Etablissement Français du Sang (EFS), especially Dr Jean-Baptiste Thibert, Dr Dominique Vanlerenberghe, and Dr Isabelle Dupont, for their assistance in collecting and providing blood samples from healthy volunteer donors for this study.

